# XX/XY chimerism of two full-sibling genomes detected by whole-genome and bisulfite sequencing of buccal swabs from a dog

**DOI:** 10.64898/2026.12.02.770919

**Authors:** Liudmilla Rubbi, Giorgia Del Vecchio, Matteo Pellegrini

**Author notes:** Corresponding author: Matteo Pellegrini. These authors contributed equally to this work (co-first authors) (Liudmilla Rubbi, Giorgia Del Vecchio).

## Abstract

**Background:** XX/XY chimerism in dogs has been reported almost only in animals with disorders of sex development (DSD), and it has been characterized by karyotyping, microsatellite typing or SNP arrays. The relationship between the two constituent genomes has never been resolved.

**Case presentation:** A neutered male mixed-breed dog with cryptorchidism and asymmetric testicular enlargement at puberty was found to carry two genomes by whole-genome sequencing (WGS; median depth 37x) of buccal-swab DNA. Compared with a non-chimeric control, 45.3% versus 14.4% of autosomal SNVs had allele fractions away from 0.5, and the log-likelihood ratio (natural log) favored a two-genome model by 71,828, against 17 in the control. Although Y-chromosome reads were present, 77% of non-pseudoautosomal X-linked sites were heterozygous, and X and Y read depth indicated about 40% XX and 60% XY DNA. The two genomes were identical by descent on both haplotypes (IBD2) across 21–23% of the autosomes, in blocks of up to 85 Mb. This matches full siblings and rejects contamination by an unrelated dog or half-siblings by unrelated sires. Targeted bisulfite sequencing of the same DNA placed the dog between cohort males and females at 76 X-inactivation CpGs, giving an XX fraction of 43% (95% CI 39–46%) from a signal independent of read depth. Methylation deconvolution suggested that the swab was only 12–21% epithelial, typical of canine buccal swabs, so the XX line could reside entirely in leukocytes.

**Conclusions:** To our knowledge, this is the first canine chimera characterized by WGS and the first in which the two constituent genomes were shown to be full siblings. Whether it arose by embryo fusion or by placental exchange of blood progenitors remains open. Chimerism can be detected incidentally from routine buccal-swab sequencing, and it can confound genotyping, sex calls and parentage testing.

## Background

A chimera carries cell populations derived from more than one zygote. In mammals this usually happens in one of two ways. Two embryos can fuse early in development, producing a tetragametic, whole-body chimera. Or co-gestating fetuses can exchange hematopoietic stem cells through anastomosed placental vessels, producing a chimera confined largely to blood. The classic example of the second route is the bovine freemartin. In marmosets, where twin exchange is the norm, chimerism extends to many tissues, including the germline [1]. In humans, tetragametic chimerism has mostly come to light incidentally, through disputed parentage [2] or DSD. A related but distinct mechanism, sesquizygotic twinning from one oocyte fertilized by two sperm, has also been documented [3].

In the domestic dog, XX/XY chimerism is rare and has almost always been ascertained through DSD (Table 1). Szczerbal et al. described a Shih Tzu with ambiguous external genitalia and a 78,XX/78,XY lymphocyte karyotype [4]. Microsatellites showed three to four alleles in blood but only one to two in hair follicles, which established leukocyte rather than whole-body chimerism. Schwartz et al. reported XX/XY leukocyte chimerism with mixed-cell testicular tumors in a Chinese Crested dog [5]. Chimeras also appear in cytogenetic surveys of canine DSD cohorts [6–8]. Most recently, Dockweiler et al. found a Siberian Husky with primary anestrus after a direct-to-consumer SNP array failed quality control [9]. Allele-frequency plots suggested two genomes, and the blood karyotype showed about 54% XX and 46% XY lymphocytes, but the authors could not distinguish chimerism from mosaicism.

**Table 1.** Published canine XX/XY chimeras compared with the present case.

| Report | Breed | Ascertainment | Tissues examined | Methods | XX:XY | Relationship of genomes |
|---|---|---|---|---|---|---|
| Szczerbal et al. 2014 [4] | Shih Tzu | DSD, ambiguous external genitalia | Blood, hair follicles | Karyotype, microsatellites | Not stated in abstract | Not determined |
| Schwartz et al. 2022 [5] | Chinese Crested | DSD; female phenotype, Sertoli and Leydig cell tumors in testes | Blood, skin fibroblasts, hair | Karyotype, SRY PCR | 80:20 (leukocytes); skin XX only | Not determined |
| Szczerbal et al. 2019, 2021 [6, 7] | French Bulldog [6]; not stated in abstract [7] | DSD in phenotypic females (cohort reports) | Blood; gonad histology (ovotestis) [6] | Karyotype | Not stated in abstracts | Not determined |
| Dockweiler et al. 2025 [9] | Siberian Husky | Primary anestrus; failed SNP-array QC | Saliva swab (array), blood; gonad histology | SNP array, karyotype | 54:46 (lymphocytes) | Not determined |
| Present case | Mixed breed | Incidental finding on WGS; cryptorchid | Buccal swabs (two, DNA pooled) | WGS, TBS | 40:60 (DNA) | Full siblings (IBD2 21–23%) |

No canine chimera has yet been characterized by whole-genome sequencing, and none has had the relationship between its two constituent genomes resolved. Dogs are polytocous, and a single litter routinely contains several dizygotic conceptuses, sometimes sired by different males. Whether a given chimera arose from full or half siblings is therefore an open question, and so is whether the second cell line extends beyond blood. Sequencing-based approaches developed for human chimeric twins show that both questions can be addressed from read-level allele fractions [10]. Here we report a dog in which XX/XY chimerism was discovered by WGS of a buccal swab. We show that the two cell lines derive from full-sibling genomes, and we use targeted bisulfite sequencing of the same DNA to estimate the XX fraction from an independent signal and to ask which cell types carry the second genome.

### Case presentation

#### Clinical history

Dante is a neutered male mixed-breed dog, recorded by his veterinary clinic as a Dachshund mix, with an estimated birth date of June 2025. Genome-wide ancestry estimates from the WGS data (see Samples and whole-genome sequencing) were 26% American Pit Bull Terrier, 13% Chihuahua, 5.5% American Staffordshire Terrier, 5.4% Miniature Schnauzer, 5.3% Dachshund and 3.1% Yorkshire Terrier, with smaller contributions (3% or less each) from Biewer Terrier, Boxer, Boston Terrier, village dogs and other breeds. He developed normally until about eight months of age. With the onset of sexual maturity, one testis enlarged to roughly three times the size of the other and then re-ascended. He was castrated at eight months (January 2026) through a scrotal incision, and the surgical record notes that he had become cryptorchid. Histopathology of the larger testis was offered but declined, and no tissue was retained. Complete blood counts in December 2025 and January 2026 were normal. He has a gray coat and weighed about 9.5 kg at 17 months of age. He was first seen as a new puppy at about four months of age; his origin and litter are not known. Other recorded conditions were minor: patchy dorsal alopecia at four months (skin scraping negative for mites), vomiting at six months, transient forelimb lameness at 12 months and a cutaneous histiocytoma at 13 months. There is no history of blood transfusion in the available records. No karyotype, additional tissues or parental samples were available.

#### Samples and whole-genome sequencing

Two buccal samples were collected separately in September 2026 with PERFORMAgene collection kits (PG-100, DNA Genotek) and shipped at room temperature. Genomic DNA (gDNA) was isolated from both samples with the vendor-supplied protocol, which includes an overnight incubation at 50 °C before extraction. The gDNA from the two samples was then combined and quantified with a Qubit assay (Invitrogen). This pooled gDNA was used for both WGS and targeted bisulfite sequencing (TBS). For WGS, 280 ng of gDNA was fragmented by sonication and subjected to end repair, dA-tailing and adapter ligation with the NEBNext Ultra II DNA Library Prep Kit (New England Biolabs). The adapter-ligated DNA was purified without size selection with NEBNext sample purification beads and enriched by 4 cycles of PCR amplification. Library quality was checked with D1000 ScreenTapes on an Agilent 2200 TapeStation. The library was sequenced on an Illumina NovaSeq X Plus (10B lane) as 2 × 150 bp paired-end reads, yielding 850 million read pairs (256.7 Gb) with a median insert size of 188 bp (interquartile range 119–285 bp).

Reads were trimmed with fastp [11] (paired-end adapter auto-detection, poly-G and poly-X trimming, quality 20, minimum length 36) and aligned with bwa-mem2 [12] to canFam4 (UU_Cfam_GSD_1.0) [13] plus a chrY scaffold (KP081776.1). Mate information was fixed and duplicates were marked with SAMtools fixmate and markdup [14]. After trimming, 831 million pairs remained; 83.6% of reads aligned and 17.4% were duplicates, and median depth at variant sites was 37x (mean 52x). Variants were called per chromosome with BCFtools mpileup/call [14] with per-allele read depths (mapping quality ≥ 20, base quality ≥ 20). Analyses used autosomal SNVs with QUAL ≥ 30 and depth between 0.5 and 1.6 times the median. A non-chimeric dog (median depth 16x), sequenced and processed identically, served as control. Analyses were run at each sample’s native depth; because lower depth makes a single genome look more mixture-like, this makes the comparison conservative. For the IBD2 window scan, the control’s window distribution defined the single-genome threshold; because window scores were sharply bimodal, the IBD2 fraction was insensitive to this threshold.

Breed ancestry was estimated directly from the WGS reads, without imputation. At 131,133 ancestry-informative SNPs covered by at least 10 reads (median 39x), the alternate-allele dosage was taken as twice the alternate read fraction, which measures the pooled allele frequency of the two cell lines. These dosages were projected by non-negative lasso regression (λ = 0.3, scaled to the reference Gram matrix, with proportions constrained to sum to one) onto an allele-frequency matrix of 318 breeds and populations built from Dog10K [15], Parker et al. [16], Shannon et al. [17] and public genomes. Because

DNA from both cell lines is pooled, the estimate describes their combined ancestry, which is appropriate here because the two lines are full siblings.

#### Targeted bisulfite sequencing

TBS libraries were prepared from the same pooled gDNA as described by Rubbi et al. [18]. Briefly, 500 ng of gDNA was sheared by sonication and subjected to end repair, dA-tailing and ligation of custom pre-methylated adapters (Integrated DNA Technologies) with the NEBNext Ultra II DNA Library Prep Kit (New England Biolabs). Pools of 16 purified libraries were hybridized to custom biotinylated DNA probes targeting canine age-associated regions and mammalian ultraconserved elements, following the manufacturer’s protocol (Integrated DNA Technologies) [18]. Captured DNA was bisulfite-converted with the EZ DNA Methylation-Gold Kit (Zymo Research) and amplified with KAPA HiFi Uracil+ polymerase (Roche) for 14 cycles (98 °C for 2 min; 14 cycles of 98 °C for 20 s, 60 °C for 30 s and 72 °C for 30 s; 72 °C for 5 min; hold at 4 °C). Library quality was checked with the High Sensitivity D1000 assay on an Agilent 2200 TapeStation. The directional library was sequenced on the same NovaSeq X Plus lane as the WGS library (2 × 150 bp), yielding 75.6 million read pairs, of which 30 million were analyzed (the same cap was applied to every sample).

Reads from Dante and from all reference samples were processed identically. Each sample was capped at 30 million read pairs, trimmed with fastp [11] (poly-G trimming, adapter auto-detection, minimum length 25 bp; 29.0 million pairs retained for Dante) and aligned to canFam4 with BSBolt v1.6.0 [19] using default parameters. Because BSBolt assigns strand per read, the swapped read order of the directional library needed no special handling. For Dante, 97.2% of read pairs mapped and 92.7% were properly paired. Duplicates were marked by position with SAMtools markdup [14] (90.8% for Dante, typical of deep capture); unique molecular identifiers were not used. CpG methylation was called with BSBolt CallMethylation, ignoring overlapping mate bases and combining both strands. Methylation at non-CpG cytosines was 0.94%, indicating a bisulfite conversion rate of about 99.1%. The analyzed panel comprised 64,732 CpGs covered by at least 10 reads in at least 80% of reference swabs, and values supported by fewer than 10 reads were set to missing. Dante had a median of 58 reads per CpG, with 58,240 CpGs at 10 or more reads.

The reference data comprised buccal swabs from 82 dogs in the Rubbi et al. dataset [18], 96 additional buccal swabs from client-owned dogs collected with the same kits, and blood from 9 gray wolves (8 of known sex) from the same study [18]. The 178 swabs served as the calibration cohort. Twelve additional wolf blood libraries, sequenced in Dante’s batch, were used only as a blood reference for the deconvolution.

X-inactivation sites were selected in two steps. First, 41 non-PAR X-chromosome CpGs (positions above 6.59 Mb) were chosen at which 4 female wolves exceeded 4 male wolves in methylation by at least 0.25 and the males were at most 0.15. The mean over these seed sites split the 178 reference swabs into 94 females and 84 males by 2-means clustering.

Second, the final 76 CpGs were those at which these females exceeded these males by at least 0.20 and the males were at most 0.15. For each sample, the score r = (m − male mean)/(female mean − male mean), where m is the sample’s mean methylation over the 76 sites, and the XX fraction q = r/(2 − r). The 95% confidence interval came from 2,000 bootstrap resamples of the 76 CpGs, each of which recomputed the female and male calibration means and Dante’s score.

#### Two genomes in one sample

At autosomal sites that are biallelic in the sample, a single diploid genome gives ALT-allele fractions near 0, 0.5 or 1. A mixture of two genomes in proportions q and 1 − q adds modes at q/2, q, 1 − q, (1 − q)/2 and their complements. We summarized this as the share of SNVs with ALT fraction 0.10–0.35 or 0.65–0.90 (“off-50%” sites) and the share that appear homozygous ALT (fraction ≥ 0.98). We also fitted a binomial mixture model over genotype-pair classes to the read counts and compared its maximized natural-log likelihood with that of a single-genome model, using 200,000 randomly sampled depth-filtered autosomal SNVs per sample.

Every read-level test showed a second genome in Dante and none in the control (Table 2, Fig. 1). In Dante, 45.3% of autosomal SNVs had ALT fractions in the off-50% ranges, against 14.4% in the control. Only 17% looked homozygous ALT, against 37% in the control, as expected when the other genome dilutes homozygous sites. The log-likelihood ratio (natural log) in favor of the two-genome model was 71,828 in Dante, against 17 in the control. The autosomal model alone identified the mixing fraction poorly: its likelihood was nearly flat between 0.26 and 0.50, so we based the fraction on the sex chromosomes.

**Table 2.** Read-level evidence for two genomes in Dante and a non-chimeric control.

| Measure | Dante (37x) | Control (16x) |
|---|---|---|
| Autosomal SNVs with off-50% ALT fraction | 45.3% | 14.4% |
| SNVs appearing homozygous ALT | 17% | 37% |
| Log-likelihood ratio, two-genome vs single-genome model | 71,828 | 17 |
| Heterozygous non-PAR X sites | 77% | 5% |
| X:autosome depth ratio (1 Mb windows) | 0.73 | 0.52 (male reference panel) |
| Y:autosome depth ratio | 0.78 | 1.31 |

Log-likelihood ratio in natural-log units, computed on 200,000 randomly sampled autosomal SNVs per sample. Off-50%, ALT fraction 0.10–0.35 or 0.65–0.90.

**Figure 1.**
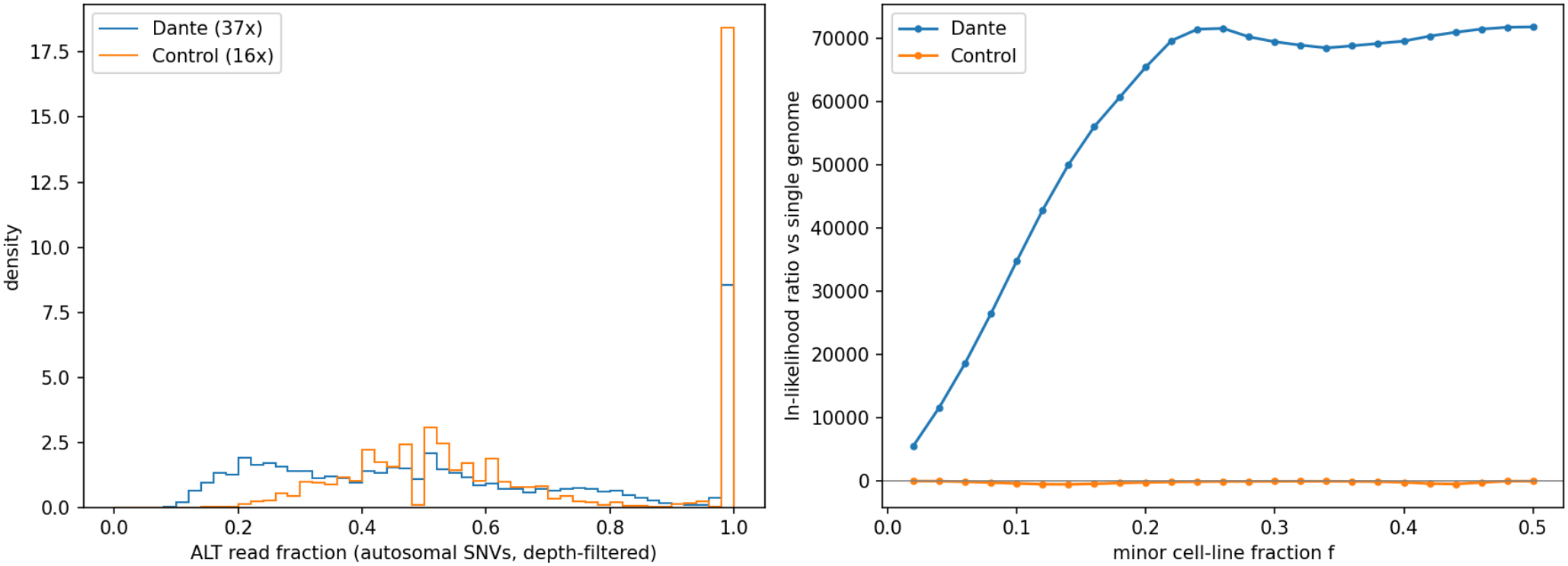
Allele-balance evidence for two genomes in the buccal-swab WGS data. (a) Autosomal ALT-allele fraction distributions for Dante (37x) and the non-chimeric control (16x). Dante shows a broad excess of sites in the off-50% ranges (0.10–0.35 and 0.65–0.90) and a depleted homozygous-ALT peak. (b) Natural-log likelihood of a two-genome model relative to a single genome across minor cell-line fractions f, computed on 200,000 randomly sampled autosomal SNVs; the profile is flat between about 0.26 and 0.50. Only sites called as variant by BCFtools are shown (QUAL ≥ 30; depth 0.5–1.6× the sample median); homozygous-reference positions and alleles below about 10% of reads are not called, so the distributions start near 0.1.

#### XX fraction from sex-chromosome dosage

We computed read depth on the non-pseudoautosomal (non-PAR) X and on the chrY scaffold, normalized to autosomal depth. If a fraction q of the DNA comes from XX cells, the expected X:autosome ratio is (1 + q)/2 and Y depth relative to a pure male is 1 − q. In a chimera, the X carried only by the XX line (inherited from its sire) appears at ALT fraction q/(1 + q), which gives a third estimate. Y heterozygosity was not used, because the Y scaffold gave artifactual heterozygous calls even in the pure-male control.

Reads mapped to the Y scaffold, so an XY cell line is present. Yet 77% of non-PAR X sites were heterozygous, against 5% in the male control, so an XX line must be present too.

Three independent estimates agreed (Fig. 2). The median X:autosome depth ratio over 1 Mb windows (non-PAR chrX) was 0.73, against 0.52 in a panel of normal males, giving q = 0.39 (± 0.007 from 5,000 bootstrap resamples of 1 Mb windows, with non-PAR chrX and autosomal windows resampled separately and the ratio of medians recomputed; this interval reflects window sampling only, not uncertainty in the male-reference scaling; without that correction q = 0.46). The Y:autosome ratio was 0.78, against 1.31 in the pure-male control, giving q = 0.40. Heterozygous X sites peaked at ALT fractions near 0.28 and 0.70, matching the q/(1 + q) = 0.29 expected at q = 0.40. About 60% of the swab DNA therefore comes from XY cells and 40% from XX cells, within the range allowed by the autosomal model.

**Figure 2.**
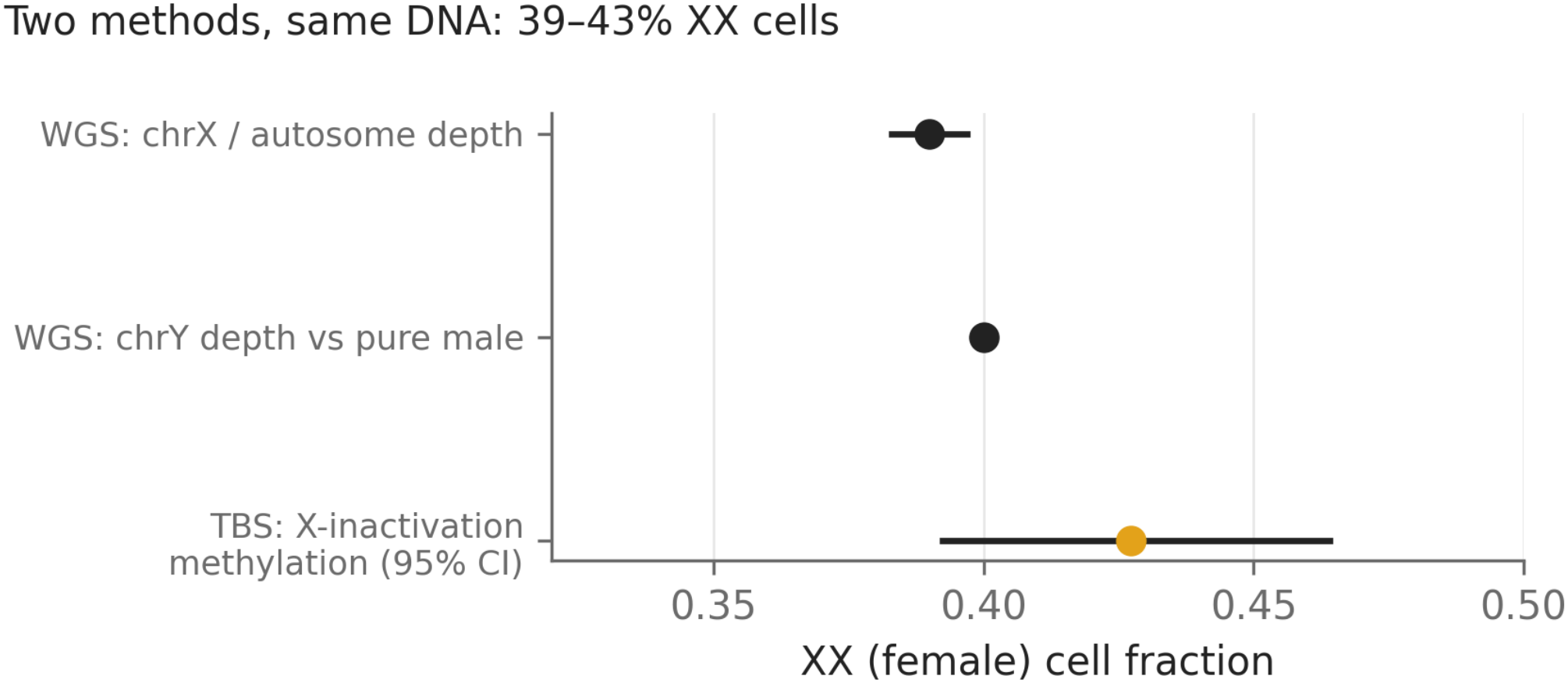
XX cell fraction estimated by two methods from the same pooled swab DNA. WGS: X:autosome depth scaled to a male reference panel (0.39; bar, bootstrap interval) and Y-chromosome depth relative to a pure male (0.40; no interval computed). TBS: X-inactivation methylation (0.43; bar, 95% CI 0.39–0.46).

#### Relationship between the two genomes

Where the two genomes are identical by descent on both haplotypes (IBD2), their genotypes are the same and the off-50% signal disappears. We tiled the autosomes into non-overlapping 1, 2 and 5 Mb windows, computed the off-50% share in each, classified windows as single-genome (IBD2) or mixture, and recorded the fraction of IBD2 windows and the longest run of consecutive IBD2 windows. Expected IBD2 is about 25% for full siblings, about 12.5% for half-siblings whose sires are brothers or father and son, about 0% for half-siblings by unrelated sires or for unrelated dogs, and about 50% for sesquizygotic twins, whose maternal contributions are identical. Kinship estimators based on population allele frequencies were tested on a deliberate mixture of two unrelated dogs, failed calibration, and are not reported.

Window scores split cleanly into two groups (Fig. 3). One group sat near 0.5 (mixture); the other sat near 0.08 (single genome), below the control’s median of 0.15. Few windows fell in between, and the single-genome windows formed long runs. They covered 22.5% of 2,244 windows at 1 Mb, 21.1% of 1,135 windows at 2 Mb and 17.8% of 465 windows at 5 Mb (Table 3). Coarser windows undercount, because a window is called single-genome only when IBD2 covers nearly all of it. The longest runs were 61, 84 and 85 Mb. Realized IBD2 between full siblings varies by a few percentage points around 25%, so 21–23% is within the full-sibling range. It is far above the near-zero expected for half-siblings by unrelated sires or for an unrelated contaminant, both of which are rejected, and well below the 50% expected for sesquizygotic twins. Half-siblings whose sires are closely related would share about 12.5%, plus some extra IBD2 from breed inbreeding; this fits less well but cannot be excluded entirely. The most likely origin is two dizygotic full-sibling conceptuses from one dam and one sire.

**Table 3.** IBD2 between the two genomes by window size.

| Window size | Windows | IBD2 windows | Longest IBD2 run |
|---|---|---|---|
| 1 Mb | 2,244 | 22.5% | 61 Mb |
| 2 Mb | 1,135 | 21.1% | 84 Mb |
| 5 Mb | 465 | 17.8% | 85 Mb |

Expected IBD2: full siblings about 25%; half-siblings by closely related sires about 12.5%; half-siblings by unrelated sires or unrelated dogs about 0%; sesquizygotic twins about 50%.

**Figure 3.**
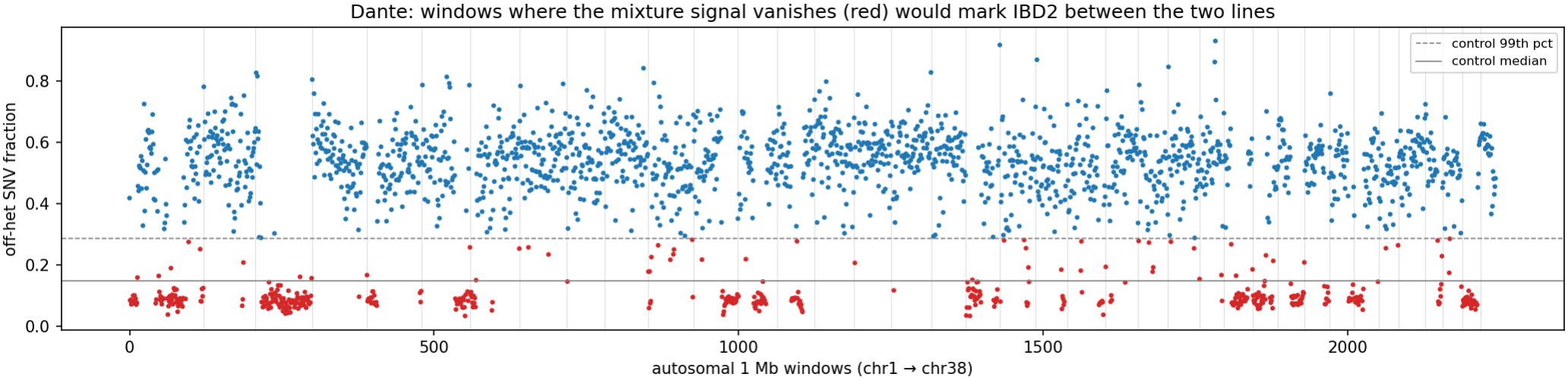
Genome-wide scan for regions where the two genomes are IBD2. Off-50% SNV fraction per 1 Mb window along chromosomes 1–38. Red points are windows scoring as a single genome (IBD2 between the two cell lines); blue points are mixture windows. The solid line marks the control median (0.15) and the dashed line the control’s 99th percentile.

#### X-inactivation methylation

We scored 76 non-PAR X-chromosome CpGs that are methylated on the inactive X, selected in wolves of known sex and refined in the 178 reference swabs (see Targeted bisulfite sequencing). The score r is scaled so that the male mean is 0 and the female mean is 1. With an XX cell fraction q, the inactive X is carried only by XX cells, so r = 2q/(1 + q).

Dante scored r = 0.60, outside both cohort distributions: the 5th–95th percentiles were −0.05 to 0.06 for males and 0.71 to 1.26 for females (Fig. 4). Three of the 178 cohort swabs also had intermediate scores (r = 0.15, 0.52 and 0.59); they could be other mixed samples, from chimerism, XXY karyotypes or contamination, but were not investigated. Wolves of known sex were classified correctly (females 0.68–0.98, males −0.05 to 0.00). Solving for q gives an XX cell fraction of 0.43 (95% CI 0.39–0.46), which agrees with the WGS estimates obtained from the same DNA with a different assay and biological signal.

**Figure 4.**
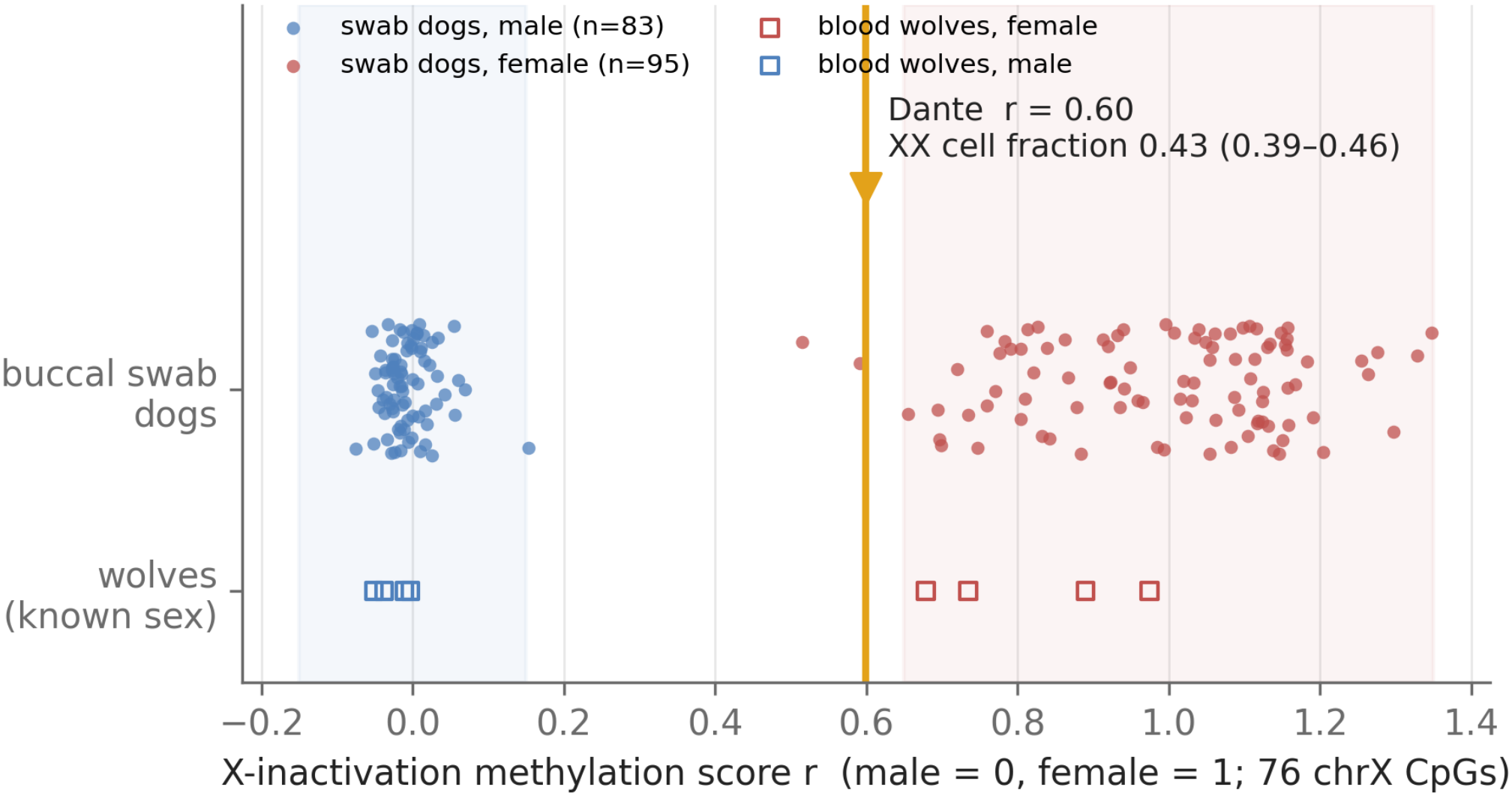
X-inactivation methylation places Dante between cohort males and females. Score r at 76 X-chromosome CpGs for 178 cohort dogs sampled by buccal swab, 8 known-sex wolves sampled from blood, and Dante (r = 0.60, corresponding to q = 0.43). Cohort dogs are colored by final score (r > 0.4 = female: 95 female, 83 male). The calibration clustering grouped one intermediate dog with the males (94 female, 84 male).

#### Cellular composition of the swab

We estimated the epithelial fraction of each swab in two ways. First, we used non-negative least squares (NNLS) deconvolution against human cell-type reference methylomes [20], keeping only markers whose blood methylation is conserved in dogs, judged against whole-blood whole-genome bisulfite sequencing (WGBS) from 19 healthy dogs [21], lifted from CanFam3.1 to canFam4 (775–1,073 markers). Second, we compared each swab directly with the dog blood profiles. The two sets of reference swabs (Rubbi et al. and additional), dog blood (leave-one-out) and wolf blood served as comparison groups.

Deconvolution placed Dante’s swab DNA at 12–13% epithelial cells by NNLS and 19–21% by direct comparison with dog blood, depending on marker stringency (12% and 19% for the marker set shown in Fig. 5). Both values are typical of canine buccal swabs: by the two methods, the additional swabs had medians of 9–10% and 16–17%, and the Rubbi et al. swabs 14–15% and 29–30%. Dog blood scored about 0% by both methods and wolf blood a median of 0% and about 2%, although a few wolf samples scored 30–57% by the direct method, so that method is noisy. Because the epithelial reference is human, these values could be underestimated by up to about twofold, which would put Dante near 40%.

**Figure 5.**
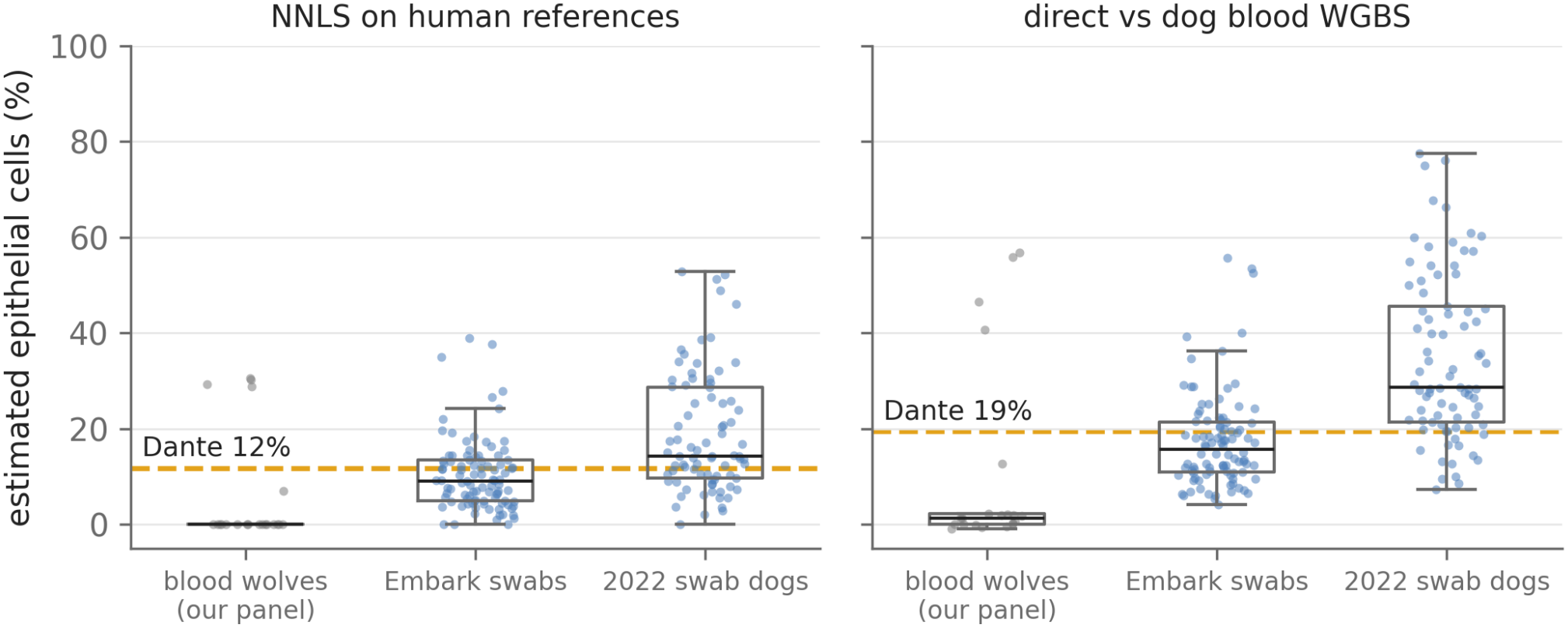
Estimated epithelial fraction of canine buccal swabs and blood. Left, NNLS deconvolution on human cell-type references with dog-conserved blood markers; right, direct comparison with dog whole-blood WGBS. Groups are wolf blood on our panel, additional reference swabs and swabs from Rubbi et al.; the dashed line marks Dante (12% and 19%). The epithelial reference is human, so absolute values may be underestimated by up to about twofold, and the direct method is noisy on the wolf blood controls (some score 30–57%).

## Discussion and conclusions

We describe a dog whose buccal swabs contain two genomes, an XY line and an XX line contributing about 60% and 40% of the DNA, and we show that the two are full siblings. Every previously described canine XX/XY chimera was ascertained through abnormal sexual development and characterized cytogenetically or with microsatellites or arrays [4–9]. Dante differs in three ways. The chimerism was detected from sequencing rather than from phenotype, genome-wide data resolved the relationship between the constituent genomes, and Dante was not ascertained through a DSD, although his history includes cryptorchidism.

The IBD2 fraction of 21–23% fits two dizygotic conceptuses from the same dam and sire. It argues against sesquizygotic twinning, which would give about 50% IBD2 [3], and against contamination or a sample mix-up with an unrelated dog. Two routes could then place both genomes in one animal: early fusion of the embryos, giving a whole-body chimera, or exchange of hematopoietic progenitors between separate fetuses through placental anastomoses, so that Dante’s blood-derived cells include those of an XX littermate. The second route is the mechanism in all canine cases where tissues were compared [4], and in human chimeric twins the buccal epithelium was genetically pure even when blood was substantially chimeric [10].

The cell composition of the swab bears directly on which route is plausible. If only hematopoietic cells were chimeric, the XX share of swab DNA would equal the leukocyte fraction multiplied by the share of leukocytes derived from the XX line, so it could not exceed the leukocyte fraction. Our estimates of 0.39–0.43 would therefore require swabs that are at least 40–43% leukocytes. Human buccal swabs collected with the same type of device are mostly epithelial (mean 81%, median about 90%) [22–24], and on that basis blood-only chimerism would look unlikely. Dog swabs, however, appear to differ: methylation deconvolution placed Dante’s swab at 12–21% epithelial cells, typical of the canine swabs we analyzed. That leaves ample room for the XX share to sit entirely in leukocytes, with roughly half of Dante’s blood derived from the XX line. PERFORMAgene devices absorb saliva along with scraped cells, and dog saliva may contribute many leukocytes, particularly with the gingival inflammation common in adult dogs. Even if the human epithelial reference underestimates the canine epithelial fraction twofold, blood-only chimerism would remain possible. Because DNA from the two swabs was pooled before library preparation, the agreement between the WGS and TBS estimates confirms the XX fraction through two independent signals but carries no information on how the XX line is distributed across tissues.

Dante’s clinical history offers suggestive but unconfirmed evidence that the XX line reaches the gonads. Asymmetric enlargement of a retained testis can reflect an ovotestis or a Sertoli-cell or germ-cell tumor, both associated with cryptorchidism and with DSD, and XX cells in a developing testis could impair the hormonal signals that drive testicular descent. Gonadal involvement would favor embryo fusion. However, cryptorchidism is common in dogs, particularly in small breeds, and without histology these observations cannot distinguish the two routes. We therefore regard embryo fusion and blood-only chimerism as both open. In leukocyte-restricted chimeras, the gonads develop from the animal’s own zygote, so a genetically male dog carrying XX blood cells would be expected to be a normal male. The DSD bias in the canine literature probably reflects ascertainment, and sequencing-based screening of buccal swabs could reveal chimeras that previously went undetected.

Buccal swabs are the standard sample for commercial canine genotyping and parentage verification. A chimeric swab can fail array quality control [9]. Worse, it can pass with wrong genotype calls at sites where the two genomes differ, and give false parentage exclusions or sex calls. Allele-balance and sex-chromosome dosage checks of the kind used here are cheap to add to sequencing pipelines and would flag such samples.

This study has limitations. Only buccal swabs were sampled, so the textbook comparison of the XX:XY ratio across tissues was not possible, and the testes were neither examined histologically nor retained. Our estimate of swab composition relies on a human epithelial reference and has not been calibrated against canine buccal epithelium. Contamination of a library with a sibling’s DNA would look the same as chimerism; we consider it unlikely, because about 40% of the DNA would have to come from a full sibling of a dog whose origin and litter are unknown, but because the two swabs were pooled before library preparation, the data cannot exclude it formally. Parental genotypes were not available, so sibship rests on IBD2 sharing, and half-siblings by closely related sires cannot be completely excluded. No karyotype or FISH was performed, and phenotypic information is from owner reports and clinical records.

In conclusion, WGS of a buccal swab identified XX/XY chimerism in a dog and showed that its two cell lines derive from full-sibling genomes, and TBS of the same DNA confirmed the XX fraction through X-inactivation methylation. Whether the XX line extends beyond blood-derived cells remains open. Chimerism should be considered when canine sequencing or array data show unexpected allele-balance patterns or discordant sex-chromosome dosage.

## Abbreviations

CI: confidence interval
DSD: disorder of sex development
IBD2: identical by descent on both haplotypes
NNLS: non-negative least squares
PAR: pseudoautosomal region
SNV: single-nucleotide variant
TBS: targeted bisulfite sequencing
WGBS: whole-genome bisulfite sequencing
WGS: whole-genome sequencing.

## Declarations

### Ethics approval and consent to participate

Buccal swabs were collected non-invasively from a client-owned dog with the owner’s informed consent to the study. Institutional animal care review was not required for this non-invasive sampling.

### Consent for publication

The owner consented to the study and to publication of this case report.

### Availability of data and materials

The sequencing data supporting the conclusions of this article (whole-genome and targeted bisulfite sequencing runs from one BioSample) are available in the NCBI Sequence Read Archive under BioProject PRJNA1571195 (https://www.ncbi.nlm.nih.gov/bioproject/PRJNA1571195). Analysis scripts are available at https://github.com/matteopellegrini/dante-chimera. The dog blood WGBS data used as a reference are available in GEO under accession GSE252908 [21].

### Authors’ contributions

LR prepared the WGS library. GdV prepared the TBS library. MP conceived the study, directed and checked the analysis, and wrote the manuscript. All authors read and approved the final manuscript.

## Acknowledgements

We thank Dante’s owner and his veterinary clinic. The computational analyses and the first draft of this manuscript were produced with Claude (Anthropic), a large language model, working under the direction of the authors. The authors checked the analyses and the text and take full responsibility for the content.

## Figure titles and legends

*Figures are uploaded as separate files at submission; they are shown here for review*.

## References

1. Ross CN, French JA, Ortí G. Germ-line chimerism and paternal care in marmosets (Callithrix kuhlii). Proc Natl Acad Sci USA. 2007;104:6278–82. 10.1073/pnas.0607426104

2. Yu N, Kruskall MS, Yunis JJ, Knoll JHM, Uhl L, Alosco S, et al. Disputed maternity leading to identification of tetragametic chimerism. N Engl J Med. 2002;346:1545–52. 10.1056/NEJMoa013452

3. Gabbett MT, Laporte J, Sekar R, Nandini A, McGrath P, Sapkota Y, et al. Molecular support for heterogonesis resulting in sesquizygotic twinning. N Engl J Med. 2019;380:842–9. 10.1056/NEJMoa1701313

4. Szczerbal I, Nowacka-Woszuk J, Nizanski W, Salamon S, Ochota M, Dzimira S, et al. A case of leucocyte chimerism (78,XX/78,XY) in a dog with a disorder of sexual development. Reprod Domest Anim. 2014;49:e31–4. 10.1111/rda.12318

5. Schwartz R, Sugai NJ, Eden K, Castaneda C, Jevit M, Raudsepp T, Cecere JT. Case report: disorder of sexual development in a Chinese Crested dog with XX/XY leukocyte chimerism and mixed cell testicular tumors. Front Vet Sci. 2022;9:937991. 10.3389/fvets.2022.937991

6. Szczerbal I, Nowacka-Woszuk J, Nizanski W, Dzimira S, Ligocka Z, Jastrzebska A, et al. Disorders of sex development are an emerging problem in French Bulldogs: a description of six new cases and a review of the literature. Sex Dev. 2019;13:205–11. 10.1159/000506582

7. Szczerbal I, Nizanski W, Dzimira S, Nowacka-Woszuk J, Stachecka J, Biezynski J, et al. Chromosome abnormalities in dogs with disorders of sex development (DSD). Anim Reprod Sci. 2021;230:106771. 10.1016/j.anireprosci.2021.106771

8. Szczerbal I, Switonski M. Clinical cytogenetics of the dog: a review. Animals. 2021;11:947. 10.3390/ani11040947

9. Dockweiler J, Rickard V, Leon-Frank D, Premanandan C, Boyko A, Kawakami T. Use of a direct-to-consumer genetic screening test for diagnosis of a chromosomal abnormality in a female dog. Clin Theriogenology. 2025;17:12703. 10.58292/CT.v17.12703

10. Yoon CJ, Nam CH, Kim T, Lee JS, Kim R, Yi K, et al. Whole-genome sequences reveal zygotic composition in chimeric twins. HGG Adv. 2024;5:100301. 10.1016/j.xhgg.2024.100301

11. Chen S, Zhou Y, Chen Y, Gu J. fastp: an ultra-fast all-in-one FASTQ preprocessor. Bioinformatics. 2018;34:i884–90. 10.1093/bioinformatics/bty560

12. Vasimuddin M, Misra S, Li H, Aluru S. Efficient architecture-aware acceleration of BWA-MEM for multicore systems. In: 2019 IEEE International Parallel and Distributed Processing Symposium (IPDPS). 2019. p. 314–24. 10.1109/IPDPS.2019.00041

13. Wang C, Wallerman O, Arendt ML, Sundström E, Karlsson Å, Nordin J, et al. A novel canine reference genome resolves genomic architecture and uncovers transcript complexity. Commun Biol. 2021;4:185. 10.1038/s42003-021-01698-x

14. Danecek P, Bonfield JK, Liddle J, Marshall J, Ohan V, Pollard MO, et al. Twelve years of SAMtools and BCFtools. GigaScience. 2021;10:giab008. 10.1093/gigascience/giab008

15. Meadows JRS, Kidd JM, Wang GD, Parker HG, Schall PZ, Bianchi M, et al. Genome sequencing of 2000 canids by the Dog10K consortium advances the understanding of demography, genome function and architecture. Genome Biol. 2023;24:187. 10.1186/s13059-023-03023-7

16. Parker HG, Dreger DL, Rimbault M, Davis BW, Mullen AB, Carpintero-Ramirez G, Ostrander EA. Genomic analyses reveal the influence of geographic origin, migration, and hybridization on modern dog breed development. Cell Rep. 2017;19:697–708. 10.1016/j.celrep.2017.03.079

17. Shannon LM, Boyko RH, Castelhano M, Corey E, Hayward JJ, McLean C, et al. Genetic structure in village dogs reveals a Central Asian domestication origin. Proc Natl Acad Sci USA. 2015;112:13639–44. 10.1073/pnas.1516215112

18. Rubbi L, Zhang H, Feng J, He C, Kurnia P, Ratan P, et al. The effects of age, sex, weight, and breed on canid methylomes. Epigenetics. 2022;17:1497–512. 10.1080/15592294.2022.2069385

19. Farrell C, Thompson M, Tosevska A, Oyetunde A, Pellegrini M. BiSulfite Bolt: a bisulfite sequencing analysis platform. GigaScience. 2021;10:giab033. 10.1093/gigascience/giab033

20. Loyfer N, Magenheim J, Peretz A, Cann G, Bredno J, Klochendler A, et al. A DNA methylation atlas of normal human cell types. Nature. 2023;613:355–64. 10.1038/s41586-022-05580-6

21. Nakamura M, Matsumoto Y, Yasuda K, Nagata M, Nakaki R, Okumura M, Yamazaki J. Unraveling the DNA methylation landscape in dog blood across breeds. BMC Genomics. 2024;25:1089. 10.1186/s12864-024-10963-2(data: GEO GSE252908)

22. Protti G, Rubbi L, Gören T, Sabirli R, Civlan S, Kurt Ö, et al. The methylome of buccal epithelial cells is influenced by age, sex, and physiological properties. Physiol Genomics. 2023;55:618–33. 10.1152/physiolgenomics.00063.2023

23. Wong YT, Tayeb MA, Stone TC, Lovat LB, Teschendorff AE, Iwasiow R, et al. A comparison of epithelial cell content of oral samples estimated using cytology and DNA methylation. Epigenetics. 2022;17:327–34. 10.1080/15592294.2021.1950977

24. Merrill SM, Konwar C, Fatima F, Dever K, MacIsaac JL, Letourneau N, et al. Impact of age-related changes in buccal epithelial cells on pediatric epigenetic biomarker research. Nat Commun. 2025;16:609. 10.1038/s41467-025-55909-8

